# Identification of Candidate Pockets at the MYC-MAX Interface for Protein-Protein Interaction Disruption

**DOI:** 10.64898/2026.12.03.771159

**Authors:** Marcel Rochera Ortega, Jordi Marti, Huixia Lu

## Abstract

The MYC proto-oncogene is a critical cancer target, but its intrinsically disordered nature makes direct inhibition challenging. Given that MYC’s binding partner MAX induces structural order in the disordered bHLHLZ domain of MYC, the MYC:MAX interface offers a potential target for disrupting their protein-protein interaction. In this work, we performed 3.6 *µ*s of all-atom molecular dynamics simulations of an isolated c-MYC and of the c-MYC:MAX heterodimer in aqueous solution to characterize how MAX’s binding impacts on c-MYC’s dynamics and to map potential inhibitor-binding sites. Our simulations show that MAX’s binding stabilizes c-MYC, maintaining a stable interface supported by an average of 344 interchain atomic contacts. This interface is remarkably anchored by two interchain salt bridges: LYS256(MAX)-GLU957(MYC) (∼90% occupancy) and ARG970(MYC)-GLU275(MAX) ( ∼70% occupancy). To identify candidate drug pockets, we integrated MDpocket cavity detection, MM-GBSA per-residue energy decomposition, and salt bridge persistence analysis. MDpocket revealed six sub-pockets in the interface region, two of which (SP2 and SP3) span both chains and are lined by hydrophobic residues that contribute significantly to binding energetics. Per-residue decomposition further showed that binding is driven by van der Waals interactions, peaking in the leucine zipper region. By combining all three analytical criteria, six critical interfacial residues were flagged by multiple methods: LEU917, VAL940 and ARG970 in MYC, and ILE218, ARG254 and LYS256 in MAX. Based on these findings, we propose SP2 and SP3 as primary candidate pockets for future *in silico* small-molecule and peptide design targeting the MYC:MAX interface.

**TOC Graphic:** 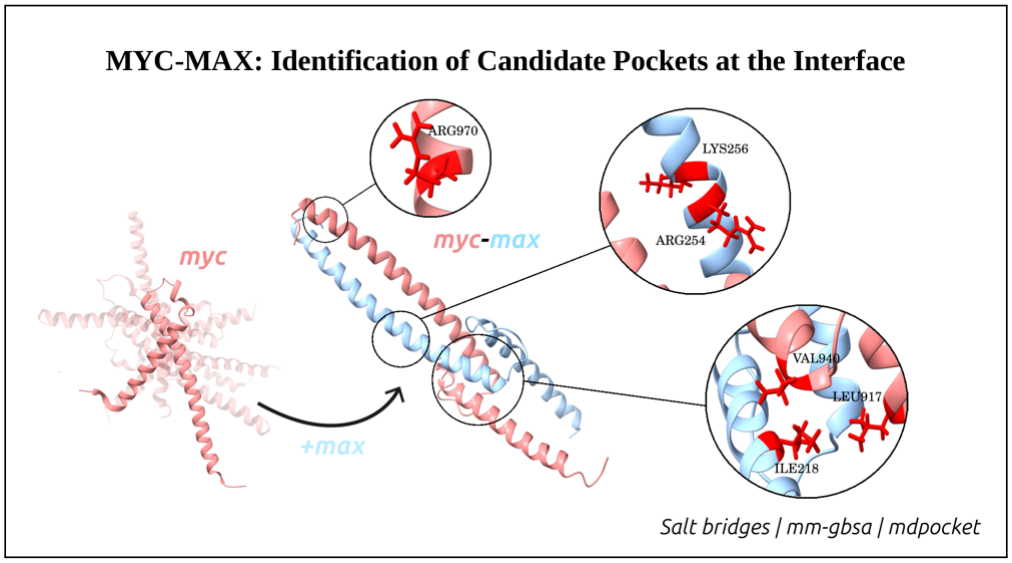

## Introduction

The MYC family of proto-oncogenes encodes a pleiotropic, basic helix-loop-helix transcription factor that coordinates a vast transcriptional network. Functioning as a master regulatory hub, MYC is essential for maintaining cellular homeostasis, driving cell cycle progression, and dictating metabolic reprogramming. While its tightly calibrated activity is physiologically required for development, tissue regeneration, and DNA damage repair,^1–4^ genomic alterations or aberrant expression often lead to tumorigenesis. Because of its fundamental regulatory roles, the MYC sequence is highly conserved across phylogenetically diverse species.^5^ Initially discovered in the avian retrovirus MC29,^6,7^ c-MYC remains one of the earliest identified proto-oncogenes. Its enduring evolutionary conservation and central involvement in biological processes further underscore its critical significance in both healthy and pathological cellular states. MYC proteins consist of three key regions: a transactivation domain at the N-terminus, a central region, and the basic helix-loop-helix/leucine zipper (bHLHLZ) domain at the C-terminus, which is characteristic of a superfamily of transcription regulators that mediate cellular responses to extracellular and intracellular signals by modulating gene expression.^8^ Such domain is structured into a basic region (for DNA binding), a helix-loop-helix (HLH) motif, and a leucine zipper (LZ). It forms a continuous alpha-helical structure that allows MYC to dimerize with MAX,^9,10^ creating a functional DNA-binding four-helix bundle.

Remarkably, in about 70% of human cancers,^1^ including Burkitt lymphoma, colorectal, and breast malignancies,^7,11^ MYC overexpression drives an excess of c-MYC:MAX complexes, fueling uncontrolled cell growth. This interaction is crucial for oncogenesis, and it has boosted modern therapeutic strategies that focus directly on disrupting the MYC-MAX dimer. Primary approaches include utilizing small-molecule inhibitors to block the physical binding interface between MYC and MAX, and employing bHLHLZ decoy peptides that mimic the dimerization domain to competitively intercept individual monomers. Other approaches include the discovery of new druggable pockets on the surfaces of isolated MYC^12^ and MAX,^13^ the targeting of which is currently under investigation. Additionally, researchers are developing strategies to promote the alternative MAX-MXD interaction, ^14^ effectively sequestering MAX and preventing the formation of the oncogenic c-MYC:MAX complex. Despite the structural challenges of targeting the intrinsically disordered MYC protein, which lacks stable binding pockets ^15–18^ and presents a large, flat interaction interface, several further innovative strategies have emerged to disrupt the oncogenic MYC-MAX dimer.^1,19,20^ Small-molecule inhibitors, such as 10074-G5^21^ and 10058-F4,^22^ can overcome this lack of structural definition by binding directly to specific segments of the monomeric basic bHLHLZ domain, inducing local structural distortions that prevent hybridization with MAX. Alternatively, Omomyc,^23,24^ a dominant-negative variant of the c-MYC transcription factor, contains four specific amino acid substitutions (E957T, E964I, R970Q, and R971N) within its bHLHLZ domain. Omomyc preferentially binds MAX and forms Omomyc/MAX or Omomyc/Omomyc complexes, while simultaneously displacing endogenous MYC-MAX dimers from DNA binding sites to halt transcription. Collectively, these direct approaches, alongside methods that shift cellular balances towards non-oncogenic MAX-MXD complexes, provide viable clinical strategies to shut down the hyperactivated MYC signaling network driving human malignancies. Although no direct MYC-targeting inhibitor has yet received regulatory approval for cancer treatment, several agents are undergoing clinical evaluation, with early-stage studies providing encouraging evidence of target engagement and preliminary clinical activity.^25–27^

In the present study, we investigate the MYC-MAX protein-protein interaction as a potential target for therapeutic intervention, with particular emphasis on the identification of structural features that may be exploited for its disruption. Given the intrinsically dynamic nature of c-MYC and the extensive, relatively shallow interface formed upon association with MAX, conventional approaches to targeting this interaction remain challenging. We therefore sought to determine how c-MYC structural dynamics are modulated by its interaction with MAX, aiming to identify transiently accessible cavities, energetically favorable regions, and key interaction hotspots at the protein-protein interface that could provide opportunities for small-molecule or peptide engagement. By integrating structural and energetic analyses of the MYC-MAX interaction, this work seeks to advance the identification of candidate binding sites within this oncogenic protein-protein interface and provide structural insights into potential strategies for pharmacological targeting of the MYC:MAX heterodimer.

## Methods

### System preparation and setups

In the present work we conducted MD simulations of two systems: isolated c-MYC and the c-MYC:MAX complex, both derived from the crystal structure deposited in the RCSB Protein Data Bank under accession code 1NKP.^28,29^ We note that the residue numbering for c-MYC and MAX used throughout this work is adopted directly from the PDB:1NKP structure file, where residue numbers serve as structural identifiers and do not necessarily correspond to the canonical protein sequence numbering. For c-MYC, the residue numbering in the structure differs from the canonical sequence numbering by an offset of 532 residues. Consequently, the numbering of c-MYC in the structure file extends beyond the current UniProt entry and identifies P01106-2 (454 amino acids) as its canonical human c-MYC sequence.

The DNA chain, solvent molecules and engineered disulfide linker present in the original crystal structure were removed prior to system preparation. Each system was fully solvated by TIP3P water molecules^30^ in potassium chloride at a physiologically relevant concentration (0.15 M). The total number of particles in the simulation boxes was 167,564 for c-MYC alone and 175,350 for the MYC-MAX system. All inputs were generated by the CHARMM-GUI solution builder^31–33^ adopting the CHARMM36m force field.^34^ Standard pH 7.0 protonation states were assigned by CHARMM-GUI with histidines modeled in the neutral *δ*-protonated (HSD) state. All bonds involving hydrogens were set to fixed lengths using the LINCS algorithm.^35^

The GROMACS 2023 package was employed^36^ for system minimization, equilibration and production simulations. The system was minimized with a steepest descent method until convergence to F_max_ ≤ 1000 kJ mol*^−^*^1^. After energy minimization, a time step of 2 fs was used in all subsequent simulations. The particle mesh Ewald (PME) method^37^ was used for the treatment of long-range electrostatic interactions, with a Coulomb cutoff of 1.2 nm. ^37^ Van der Waals interactions were treated with a force-switch modifier between 1.0 and 1.2 nm. Three independent replicas were generated per system from the same starting structure, differing in initial velocities and equilibration lengths (500 ps, 1000 ps and 1500 ps) under the NVT ensemble. Initial velocities were drawn from a Maxwell-Boltzmann distribution at the target temperature, using a different random seed for each replica. Equilibration was performed in two consecutive stages of equal length per replica (250+250 ps, 500+500 ps, and 750+750 ps for replicas 1-3, respectively), following the CHARMM-GUI default equilibration protocol.^33^ Harmonic position restraints were applied to non-hydrogen protein atoms throughout equilibration and released in a stepwise manner: the first stage used force constants of 400.0 kJ mol*^−^*^1^ nm*^−^*^2^ (backbone) and 40.0 kJ mol*^−^*^1^ nm*^−^*^2^ (side chains), reduced to 100.0 and 20.0 kJ mol*^−^*^1^ nm*^−^*^2^, respectively, in the second stage. Production simulations were performed under the NPT ensemble using the V-rescale thermostat at 298.15 K^38^ and the C-rescale barostat at 1.0 bar.^39^ Each replica of both systems were simulated for 600 ns, yielding a total of 1.8 *µ*s of production trajectories of each system. Periodic boundary conditions were applied in all three directions.

### Data analysis and visualization

The backbone Root Mean Square Deviation (RMSD) was calculated as

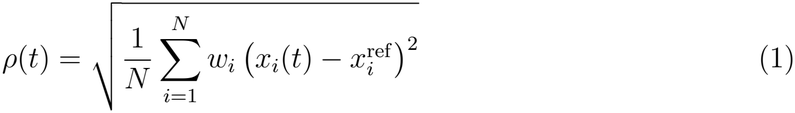

where *x_i_*(*t*) and *x*^ref^_*i*_ are the coordinates of atom *i* at time *t* and in the reference structure, respectively, and *N* is the number of atoms in the selection. Backbone coordinates were optimally superimposed onto the reference at each frame prior to RMSD calculation, and atoms were weighted equally (*w_i_* = 1). RMSD reports the overall conformational drift of the protein from the reference (crystal) structure over the trajectory.

The per-residue Root Mean Square Fluctuation (RMSF) was calculated as

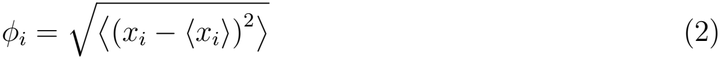

where ⟨*x_i_*⟩ is the time-averaged position of atom *i* (C*α*) following alignment of the trajectory to a reference structure, and ⟨·⟩ denotes the time average. RMSF was computed without mass weighting and reports the local flexibility of each residue around its mean position.

Finally, the Radius of gyration (Rg) was calculated as

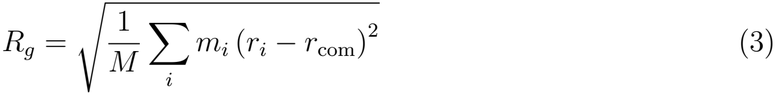

where *m_i_* is the mass of atom *i*, *M* = Σ*_i_ m_i_* is the total mass of the selection, *r_i_* is the position of atom *i*, and *r*_com_ is the center of mass of the selection. *R_g_* is mass-weighted and reports the overall compactness of the protein, increasing upon unfolding or extension and decreasing upon compaction. Inter-chain interface contacts were defined as pairs of heavy atoms within a cutoff distance of 4.5 Å, and inter-chain salt bridges were identified using a cutoff of 4.0 Å, retaining only those present in all three replicas with a mean occupancy above 30%.

Per-residue binding free energy contributions were estimated using the MM-GBSA decomposition method as implemented in gmx_MMPBSA 1.6.4.^40^ Calculations employed the Generalized Born model of Onufriev, Bashford and Case (igb = 2)^41^ with a salt concentration of 0.150 M and default internal/external dielectric constants (*ε*_int_ = 1.0, *ε*_ext_ = 78.5). Trajectories were subsampled starting from frame 1 with an interval of 50 frames, yielding 241 snapshots per replica (one every 2.5 ns), to reduce temporal correlation between consecutive snapshots. Per-residue contributions were computed using the additive decomposition scheme (idecomp = 1), taking the ΔTOTAL term of the DELTAS block (complex – receptor — ligand), averaged over snapshots and then over the three replicas. Residues were preselected for decomposition by gmx_MMPBSA using a 6 Å distance criterion between receptor and ligand heavy atoms, applied independently to each replica (112, 119 and 122 residues for replicas 1-3, respectively). Only the 104 residues selected in all three replicas were retained, so that every reported contribution is a mean over the same three trajectories. A residue was considered an energetic hotspot when its mean contribution was ≤ −2 kcal mol*^−^*^1^, a convention adopted by analogy with the alanine-scanning hotspot definition of Bogan and Thorn.^42^

Pocket analysis and identification were performed using fpocket/mdpocket (v4.2.3).^43,44^ Data processing and visualization were performed using NumPy 1.26.4,^45^ SciPy 1.14.1,^46^ MDAnalysis 2.10,^47,48^ Seaborn 0.11.2,^49^ Pandas 1.5.3,^50^ GridDataFormats 1.1.0^51^ and Matplotlib 3.7.3.^52^ Molecular visualization was carried out using VMD 2.0^53^ and ChimeraX 1.12.^54^

## Results and discussion

Main results are organized in four sections. In section 1 we characterize the conformational dynamics of an isolated c-MYC motif, in section 2 we quantify the structural stabilization induced by MAX binding, in section 3 we analyze the persistence and composition of the MYC-MAX binding interface, and finally in section 4 we identify candidate cavities at the interface through a three-method consensus pipeline combining trajectory-based pocket detection, per-residue MM-GBSA decomposition and persistent salt bridge analysis.

### 1. Conformational disorder of isolated c-MYC

The structural dynamics of the isolated c-MYC were characterised across three independent 600 ns production trajectories, as explained above. The backbone RMSD with respect to the crystal structure remained high throughout all replicas, with a combined mean of 10.55 ± 3.30 Å (Figure 1A), indicating high structural flexibility in the isolated c-MYC. Notably, individual replicas showed substantial variability in mean RMSD (Replica 1: 13.32 ± 3.53 Å; Replica 2: 6.90 ± 2.68 Å; Replica 3: 11.42 ± 3.12 Å), suggesting that isolated c-MYC explores distinct conformational ensembles across independent simulations initiated from the same starting structure, consistent with the behavior of an intrinsically disordered protein (IDP).^55^

**Figure 1:**
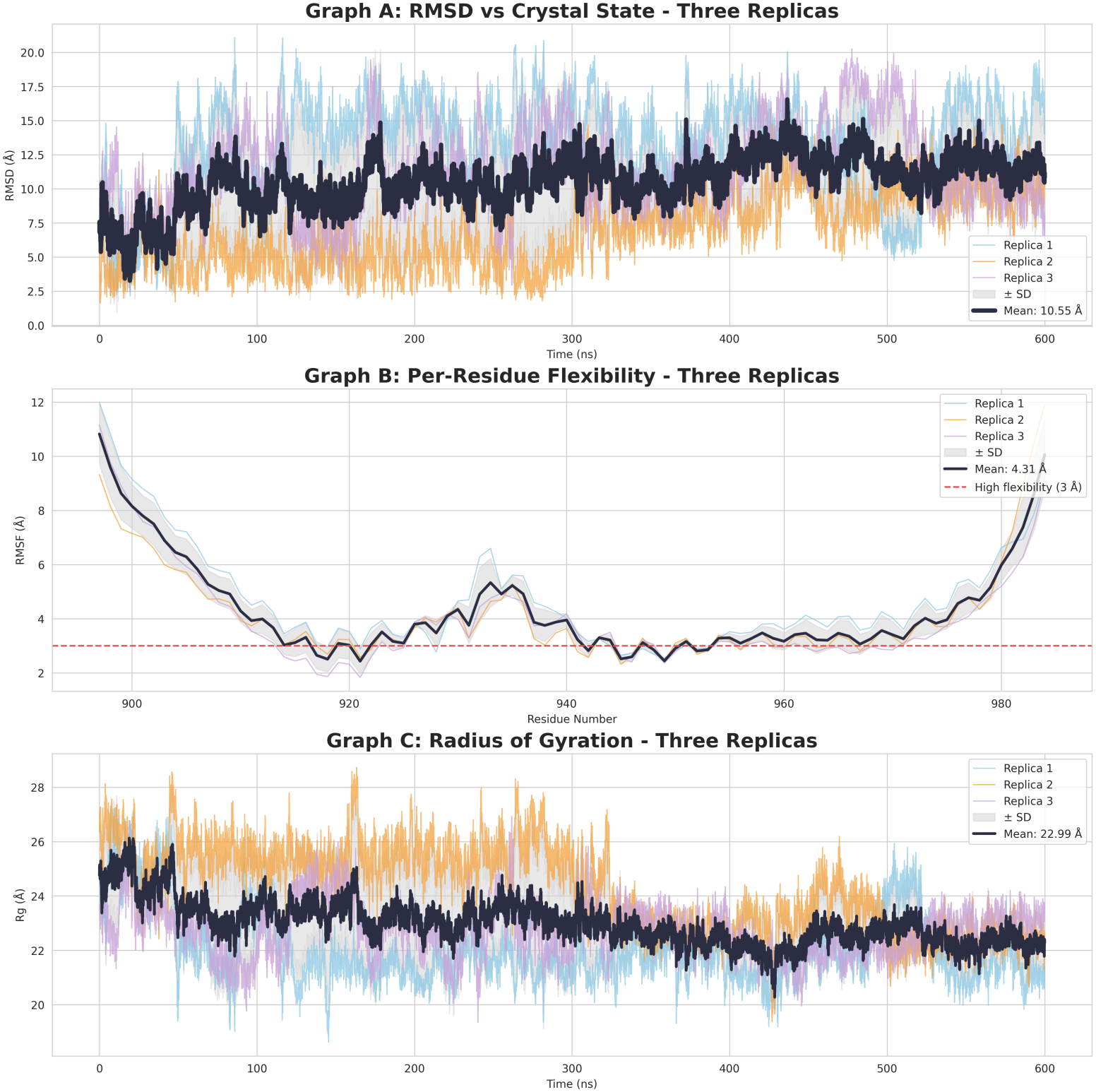
Structural dynamics of isolated c-MYC across three independent replicas. Graph A: backbone RMSD with respect to the crystal structure. Graph B: per-residue RMSF, with the 3 Å high-flexibility threshold indicated by a dashed red line. Graph C: radius of gyration. Shaded areas represent ±1 standard deviation (SD) across the average value of the three replicas.

Despite this global variability, the per-residue flexibility analysis, as illustrated by the RMSF profiles in Figure 1B, revealed a consistent pattern across all three replicas (mean RMSF: 4.75, 4.17 and 4.02 Å respectively), with pronounced flexibility at the N-terminal region (residues 897-906, RMSF > 6 Å) and C-terminal tail (residues 980-984, RMSF > 6 Å). The Rg profiles (Figure 1C) across the three independent replicas revealed a progressive decrease in Rg over the course of the simulations, indicating a tendency of isolated c-MYC to adopt more compact conformations relative to the initial helix-loop-helix crystal structure. These findings suggest that, in the absence of MAX binding, c-MYC undergoes substantial conformational rearrangements and is unable to maintain its initial three-dimensional structural arrangement. The results show that while c-MYC explores different global conformations, the local flexibility and Rg profile of individual residues is reproducible across the three replicas. Taken together, these results indicate that isolated c-MYC may lack the stable three-dimensional folded structure, motivating the characterisation of the c-MYC:MAX complex as the relevant structural state for interfacial pocket identification and Protein-Protein Interaction (PPI) inhibitor design.

### 2. MAX binding stabilises c-MYC conformation

To assess the structural impact of MAX binding on c-MYC structural dynamics, backbone RMSD, per-residue RMSF and Rg profiles were compared between isolated c-MYC and the c-MYC:MAX complex across three independent simulation replicas (Figure 2).

**Figure 2:**
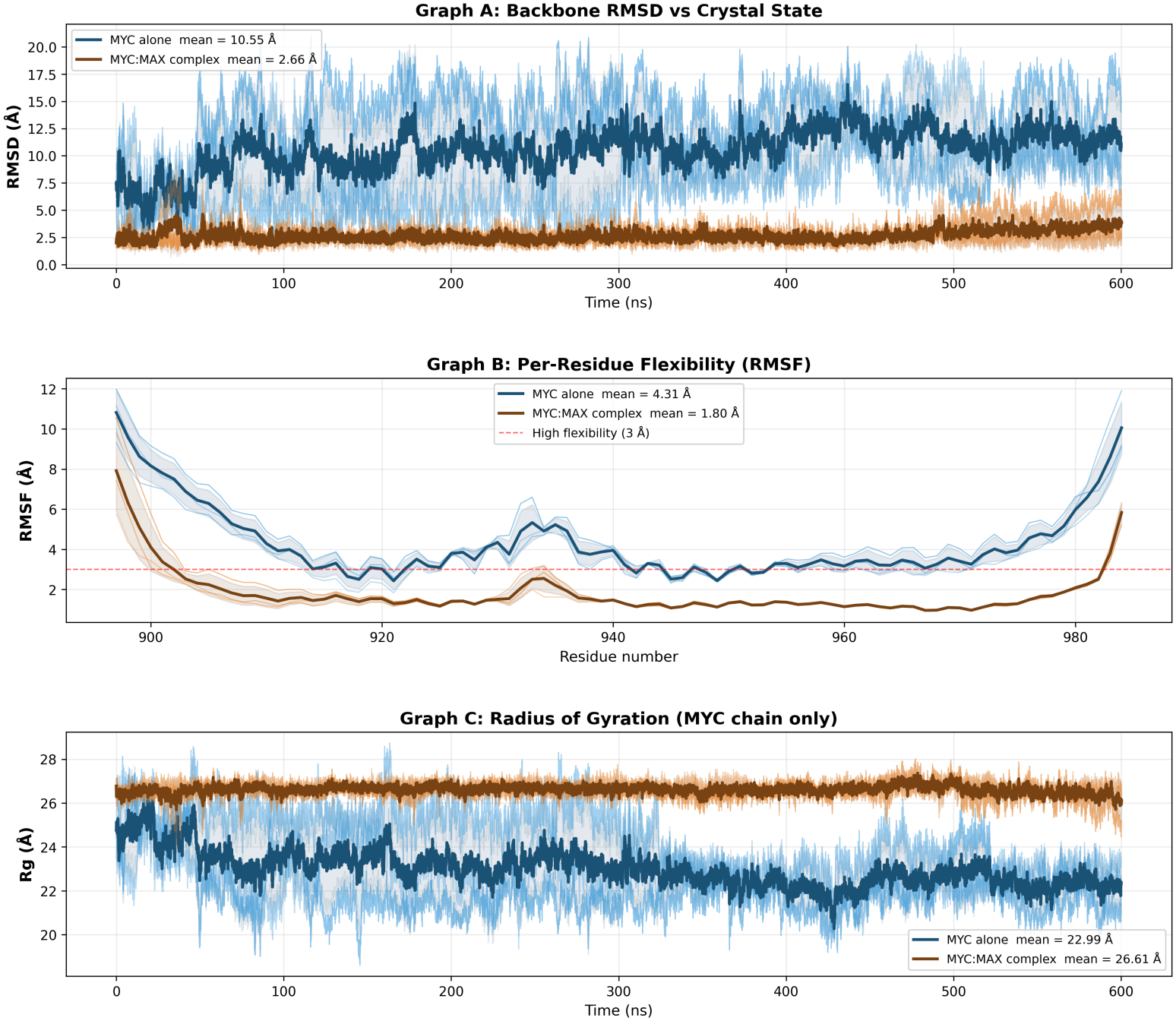
Comparative structural dynamics of isolated c-MYC and the c-MYC:MAX complex. Graph A: backbone RMSD with respect to the crystal structure. Graph B: per-residue RMSF, with the 3 Å high-flexibility threshold indicated by a dashed red line. Graph C: Rg profile of the MYC chain. Solid lines represent the mean across three replicas; shaded areas represent ±1 standard deviation.

MAX binding resulted in a dramatic reduction in backbone RMSD, from a global mean of 10.55 ± 3.30 Å in isolated c-MYC to 2.66 ± 0.31 Å in the complex (ΔRMSD = −7.89 Å).

Critically, inter-replica variability was also reduced in the complex (Replica 1: 2.95 ± 1.10 Å; Replica 2: 2.69 ± 0.51 Å; Replica 3: 2.34 ± 0.87 Å), in contrast to the wide spread observed for isolated c-MYC (6.90-13.32 Å across replicas). This convergence indicates that MAX binding constrains c-MYC to a well-defined conformational state across three replicas started from the same crystal structure. Per-residue flexibility analysis corroborated these findings. Mean RMSF decreased from 4.31 ± 0.38 Å in isolated c-MYC to 1.80 ± 0.19 Å in the complex (ΔRMSF = −2.51 Å), with the majority of residues falling below the 3 Å high-flexibility threshold upon MAX binding. The N-terminal and C-terminal regions, which exhibited RMSF values exceeding 6 Å in isolated c-MYC, showed markedly reduced fluctuations in the complex, indicating that MAX stabilises the entire bHLHLZ domain. Analysis of the radius of gyration revealed that c-MYC maintains a more extended conformation in the complex (26.61 ± 0.087 Å) compared to the isolated protein (22.99 ± 1.19 Å, ΔRg = +3.62 Å). This increase is consistent with the known behaviour of IDPs, which tend to collapse into compact disordered globules in isolation and adopt extended, organised conformations upon binding to a structured partner.^55^

### 3. The MYC-MAX binding interface is stable and persistent

To characterize the MYC-MAX binding interface, interchain atomic contacts between heavy atoms within a 4.5 Å cutoff were monitored throughout the three production trajectories. The interface maintained a mean of 344 contacts across all replicas (Replica 1: 343; Replica 2: 338; Replica 3: 351), with no temporal drift observed over the 600 ns analysis window (Figure 3). The consistency across replicas indicates that the c-MYC:MAX complex remains stably assembled throughout the simulations.

**Figure 3:**
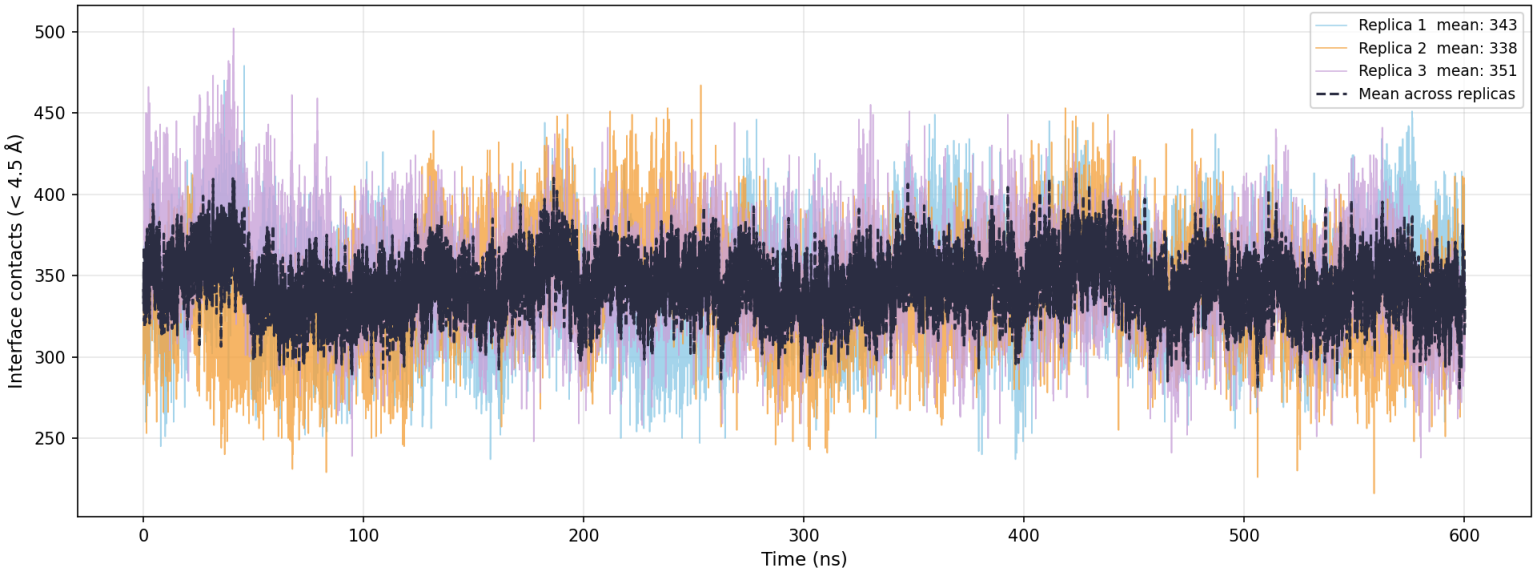
Mean MYC-MAX interface contacts, defined as pairs of heavy atoms within a cutoff distance of 4.5 Å.

Analysis of persistent interchain salt bridges (cutoff 4.0 Å, occupancy threshold 30%) identified two conserved electrostatic interactions present across all three replicas (Figure 4): LYS256(MAX)-GLU957(MYC), with a mean occupancy of ∼90%, and ARG970(MYC)-GLU275(MAX), with a mean occupancy of ∼70%. Both interactions were maintained well above the 30% threshold in all replicas, with a larger inter-replica spread for ARG970-GLU275 than for LYS256-GLU957. The high occupancy of LYS256-GLU957 in particular suggests this interaction acts as a primary electrostatic anchor at the MYC-MAX interface. This finding is consistent with the Omomyc design strategy,^23,24^ which incorporates mutations at two of the four targeted positions, GLU957 (E957T) and ARG970 (R970Q), highlighting the potential functional relevance of these residues in modulating the MYC-MAX interaction.

**Figure 4:**
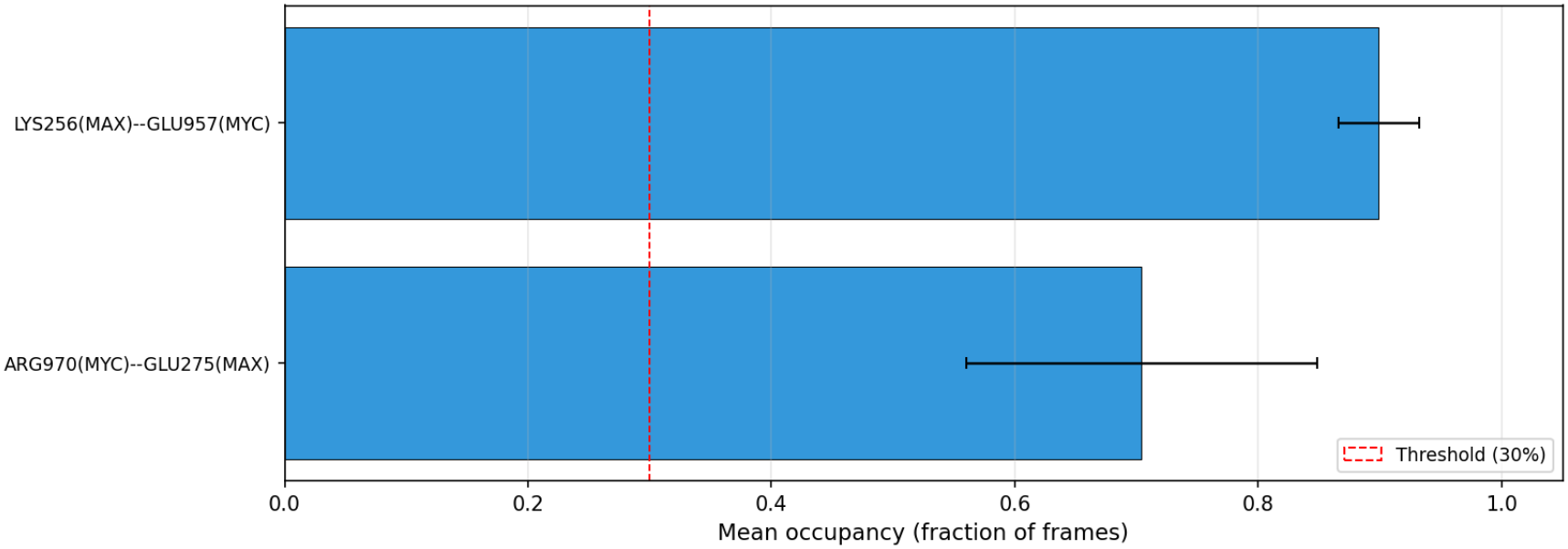
Consensus interchain salt bridges in the c-MYC:MAX complex, present in all three replicas. Cutoff was set to be 4.0 Å. Only interactions present in all three replicas with mean occupancy above 30% are shown. Error bars represent ±1 standard deviation across replicas.

### 4. Candidate pocket characterisation at the MYC-MAX interface

To identify candidate cavities and key residues at the MYC-MAX interface, an integrative analysis combining three complementary approaches was employed:

1. Trajectory-based pocket detection with MDpocket^43^ for searching potential ligand-binding pockets on the surface of the c-MYC:MAX complex;

2. Per-residue energetic decomposition with MM-GBSA^40,56^ to estimate how much each residue contributes to the MYC-MAX binding free energy;

3. Persistent salt bridge analysis to identify long-lived electrostatic interactions that may contribute to the interface stabilization, as described in section 3.

Results from these three approaches were integrated to identify consensus candidate residues, defined as those identified by multiple, (i.e. at least two) of the three methods.

### 4.1 Trajectory-based pocket detection

Cavity detection was performed using MDpocket 4.2.3,^43^ which extends the Voronoi tessellation-based Fpocket algorithm^57^ to conformational ensembles. Rather than selecting a single representative frame for initial pocket identification, the three 600 ns production replicas were first superimposed onto a common crystal structure and concatenated into a single 1800 ns pooled trajectory prior to cavity detection.^43^ MDpocket was run once on the pooled trajectory, producing a single frequency map with threshold at the default isovalue (0.5).^43^ Contiguous voxels above threshold (26-connectivity) were partitioned into individual sub-pockets. Grid voxels had isotropic dimensions of 1 Å per side (voxel volume = 1 Å^3^), so cluster size in number of voxels is numerically equivalent to volume in Å^3^; clusters smaller than 5 Å^3^ (i.e., fewer than 5 contiguous voxels) were discarded as noise. Residues with a C*α* atom within 5 Å of a sub-pocket’s voxel envelope were assigned as that sub-pocket’s core lining residues.^58^

This procedure identified six sub-pockets at the MYC-MAX interface (Table 1 and Figure 5). Each sub-pocket was then re-analysed individually using MDpocket’s pocket-characterization mode. Results showed two sub-pockets (SP2 and SP3) containing lining residues from both MYC and MAX and were therefore interfacial. The remaining four (SP1, SP4-SP6) were single-chain, consistent with PPI interfaces presenting several small pockets rather than one large cavity.^59^

**Table 1:**
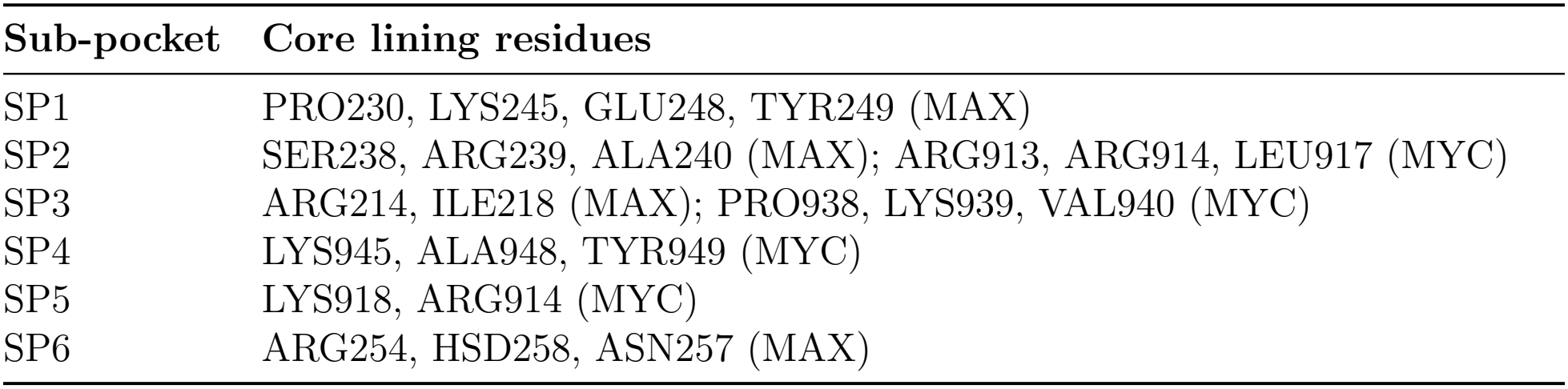
Consensus sub-pockets identified by MDpocket frequency grid clustering of the pooled 1800 ns combined trajectory (isovalue 0.5, minimum cluster size 5 Å^3^)

**Figure 5:**
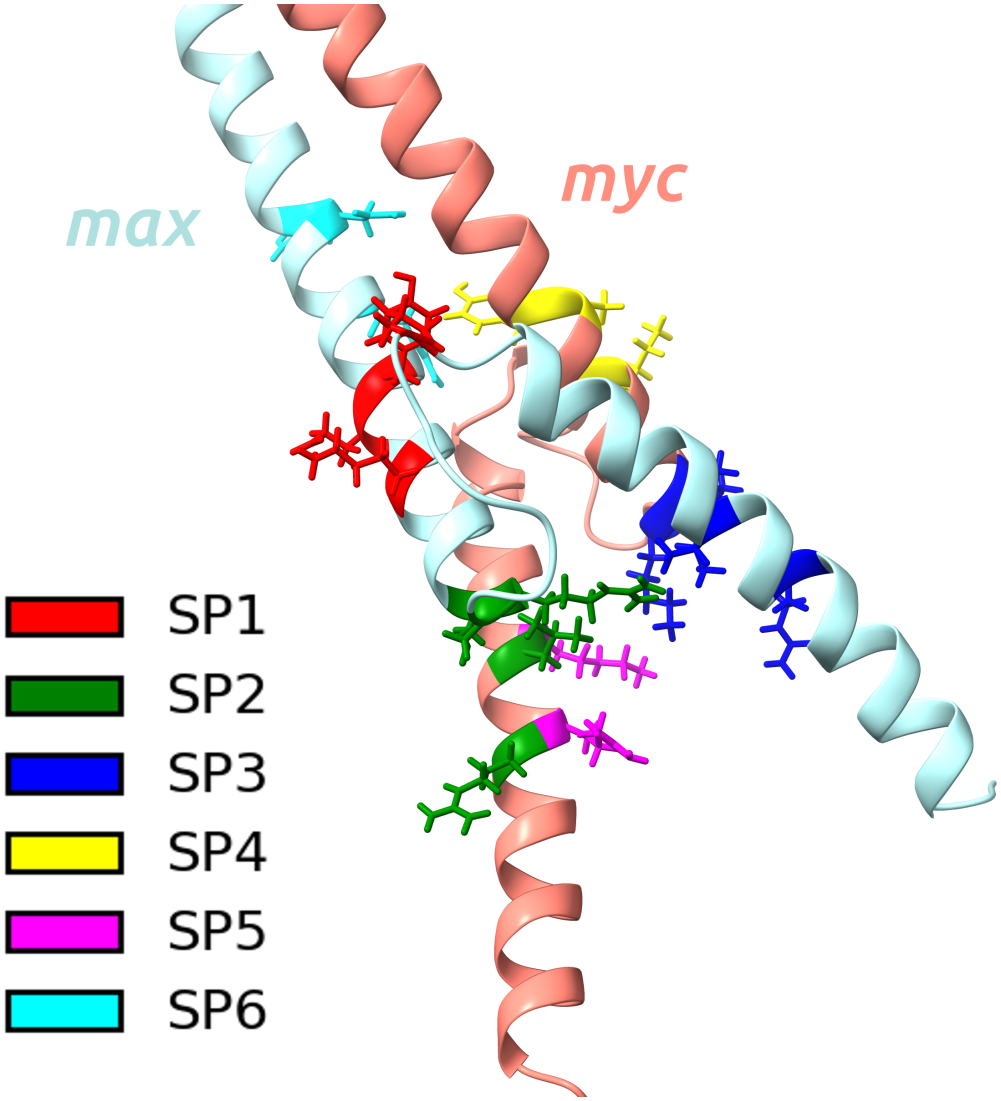
View of the three-dimensional localization of the six consensus sub-pockets at the MYC-MAX bHLHLZ interface.

The location of SP2 and SP3 is consistent with a site previously predicted at the interface between the MYC and MAX basic-HLH regions, using static pocket detection on the same 1NKP structure.^60^ Four of the ten residues previously reported (LEU917 and LYS939 in MYC, and ILE218 and ARG239 in MAX) are also found in our sub-pockets. Notably, the two residues that Carabet et al.^60^ describe as shaping the hydrophobic core of their site, LEU917 and ILE218 each line one of our two interfacial sub-pockets (SP2 and SP3, respectively). The remaining residues (ARG212, ARG215, ASP216 and LYS219 of MAX) belong to the basic region contacting the DNA backbone and therefore fall outside both our identified sub-pockets and decomposition, which was performed on the DNA-free dimer.

Several descriptors, including the per-snapshot pocket volume, hydrophobicity score, local hydrophobic density, and polarity score were extracted for each cavity across the pooled 1800 ns trajectory using MDpocket’s pocket-characterization mode. The average values of the descriptors across the frames within each sub-pocket are presented in Table 2. Pocket volume refers to the volume of the cavity identified in each snapshot and the hydrophobicity score represents the mean hydrophobicity of the residues lining the pocket, with higher values indicating a more hydrophobic pocket environment. Local hydrophobic density measures the density of hydrophobic residues or hydrophobic character within the local pocket environment, providing an indication of how concentrated hydrophobic regions are around the cavity. Polarity score represents the mean polarity of the residues lining the pocket, with higher values indicating a more polar pocket environment. Finally, the detection frequency (%) is the percentage of frames in which the pocket was identified by MDpocket. Together, these descriptors characterize the cavity in terms of its size and the chemical properties of its lining, allowing the six candidate sub-pockets to be compared according to both their structural dimensions and physicochemical environment.

**Table 2:**
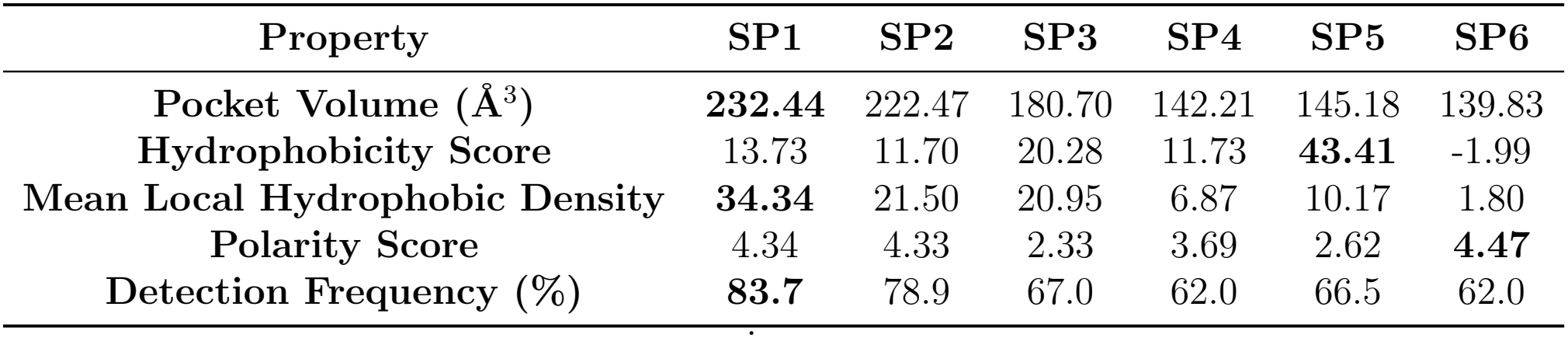
Table of physicochemical properties of the MYC-MAX interface pocket across the full trajectory by MDpocket. Frames without a detected cavity were excluded. The highest score of each descriptor is highlighted in bold characters.

| **Property** | **SP1** | **SP2** | **SP3** | **SP4** | **SP5** | **SP6** |
|---|---|---|---|---|---|---|
| **Pocket Volume (Å<sup>3</sup>)** | **232.44** | 222.47 | 180.70 | 142.21 | 145.18 | 139.83 |
| **Hydrophobicity Score** | 13.73 | 11.70 | 20.28 | 11.73 | **43.41** | -1.99 |
| **Mean Local Hydrophobic Density** | **34.34** | 21.50 | 20.95 | 6.87 | 10.17 | 1.80 |
| **Polarity Score** | 4.34 | 4.33 | 2.33 | 3.69 | 2.62 | **4.47** |
| **Detection Frequency (%)** | **83.7** | 78.9 | 67.0 | 62.0 | 66.5 | 62.0 |

.

As shown in Table 2, SP1 and SP2 are the most persistent cavities, detected in 83.7% and 78.9% of frames, compared with 62-67% for SP3-SP6. They are also the largest, with similar mean volumes of 232 and 222 Å^3^ when present, followed by SP3 (181 Å^3^) and SP4-SP6 (140-145 Å^3^). SP1 has the highest local hydrophobic density (34.3), together with a polarity score of 4.3, indicating a mixed hydrophobic-polar lining. SP2 has a comparable polarity (4.3) with intermediate hydrophobic density (21.5). SP3 is the least polar pocket (2.3) with a relatively high hydrophobicity score (20.3). SP5 exhibits by far the highest hydrophobicity score (43.4) and is characterized by a small hydrophobic cavity, indicating that ligands binding within SP5 may be primarily driven by the hydrophobic effect. In contrast, SP6 is the only pocket with a negative score (−2.0) and is among the most polar (4.5), this is consistent with the presence of ARG, HSD and ASN lining the pocket. Because per-frame fluctuations are large (see Figure 6 and Figures S1-S3 of the Supporting Information (SI)), we compare pockets only where differences clearly exceed this spread: the persistence and size of SP1 and SP2 relative to the other four, the hydrophobic density of SP1, the hydrophobicity of SP5, and the polarity of SP6.

**Figure 6:**
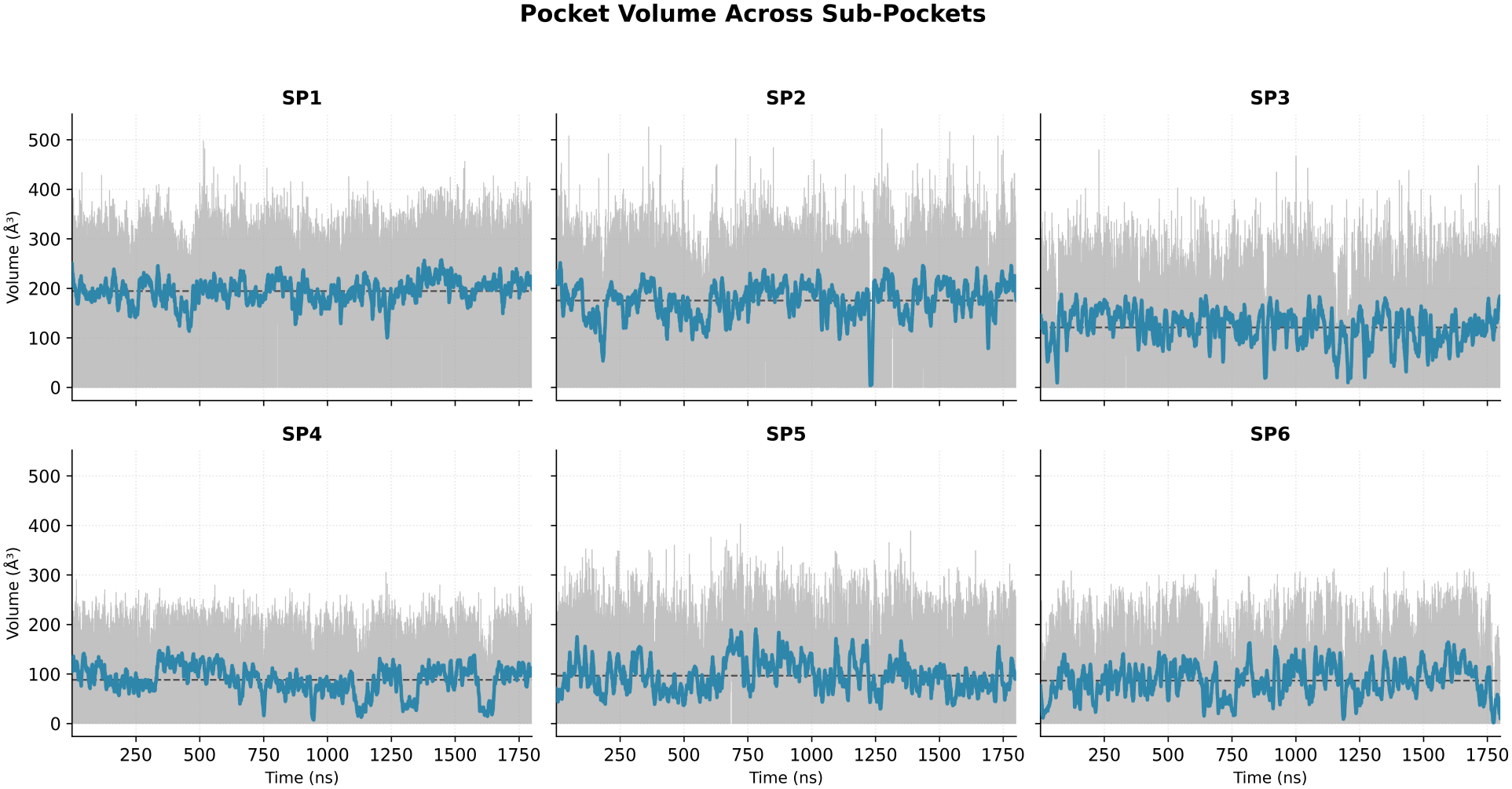
Volume of the six sub-pockets along the pooled 1800 ns trajectory. Dashed lines show the average values

The time series of the four descriptors show that all six sub-pockets are present along the 1800 ns trajectory and fluctuate around stable mean values, although the per-snapshot values vary widely. Short-lived drops do occur: the volume and polarity of SP2 fall close to zero once, near 1230 ns, and SP3 and SP4 show repeated brief drops in volume, so these pockets can close transiently. SP1 keeps the highest local hydrophobic density throughout the pooled trajectories, and the high hydrophobicity of SP5 persists along all the pooled trajectories despite large fluctuations.

### 4.2 Per-residue MM-GBSA decomposition

To identify energetically important residues independently of geometric criteria, per-residue binding free energy decomposition was performed using MM-GBSA method implemented in gmx_MMPBSA.^40,61^ As commonly recognized, MM-GBSA calculations are prone to systematic overestimation of absolute binding free energies,^56^ consequently the per-residue contributions reported here are used exclusively for relative ranking and not interpreted as quantitative thermodynamic values. ^40^

Since no standard threshold exists for per-residue MM-GBSA contributions, residues with Δ*G* ≤ −2 kcal mol*^−^*^1^ were considered energetically relevant, a convention adopted here by analogy with the classical alanine-scanning hotspot definition.^42^ Only the 104 residues consistently decomposed across all three independent replicas were retained for analysis. 29 of them have passed this threshold (Figure 7), with contributions highly reproducible across replicas (e.g. LEU917, −2.32 ± 0.04 kcal mol*^−^*^1^). LEU917 and ILE218 (−2.10 ± 0.08 kcal mol*^−^*^1^) were also identified in Section 4.1 as key components of the hydrophobic core, lining the SP2 and SP3 subpockets, respectively. Most of them (20 of 29) are leucine, isoleucine and valine residues of the leucine zipper and helix-loop-helix core, led by LEU967, ILE950 and ILE250 (−3.85 to −4.00 kcal mol*^−^*^1^). Splitting each contribution into its energy terms (Table S1-S2 of the SI) shows that these residues bind through van der Waals packing: summed over the 29 residues, the van der Waals term (−84.9 kcal mol*^−^*^1^) accounts for the net binding, whereas the gas-phase electrostatic term (−84.1 kcal mol*^−^*^1^) is almost entirely offset by the polar solvation penalty (+98.6 kcal mol*^−^*^1^).

**Figure 7:**
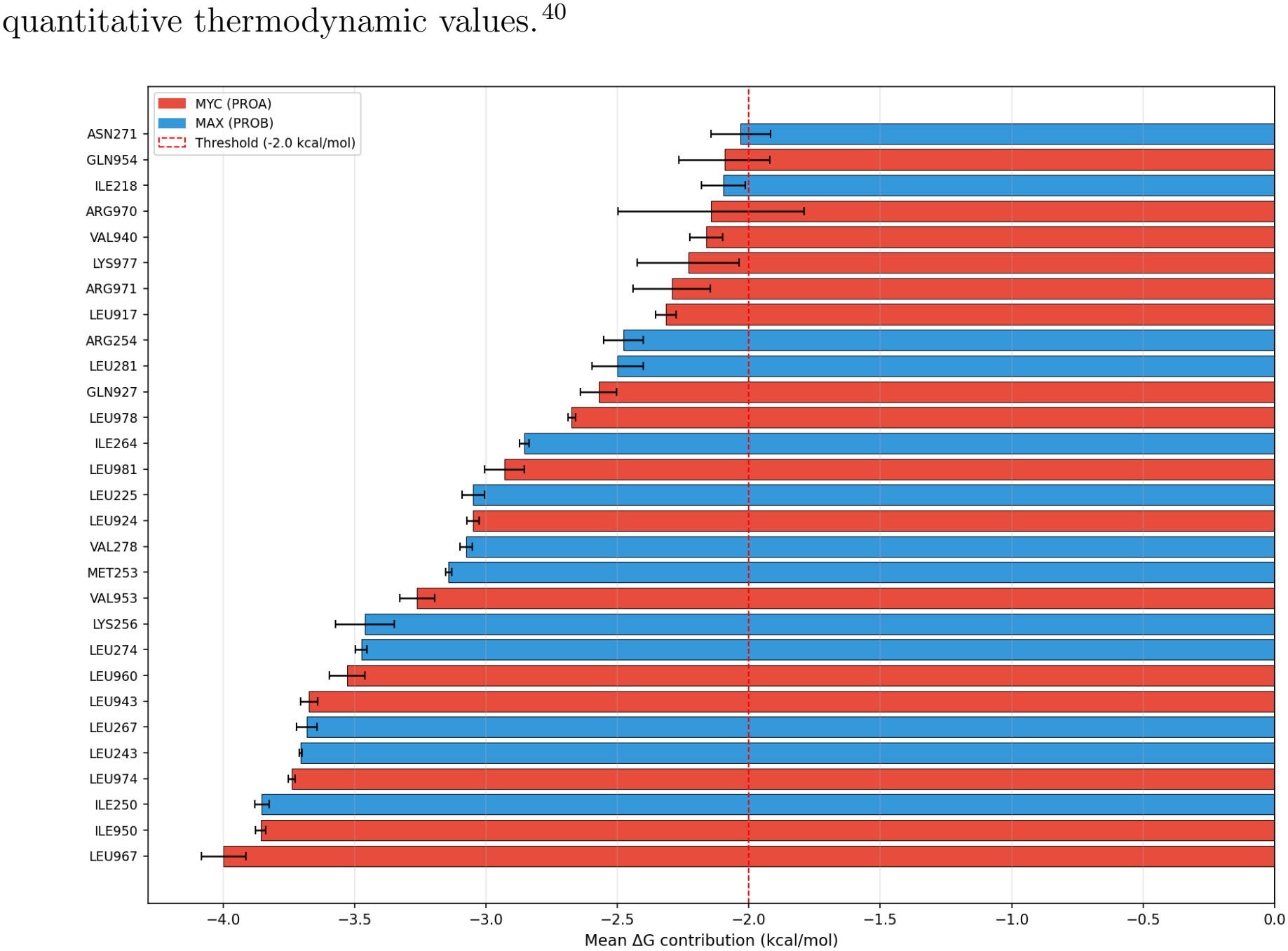
Per-residue MM-GBSA binding free energy decomposition for MYC-MAX interface residues with Δ*G* ≤ −2 kcal mol*^−^*^1^, ranked by energetic contribution. Results represent the consensus across three independent replicas. Absolute values are systematically overestimated and should be interpreted as a relative ranking only.^56^

On the other hand, for charged residues the net contribution results from the balance between electrostatic attraction and the desolvation penalty paid upon binding. Several basic residues retain a favourable balance and pass the threshold, namely LYS256 (−3.46 kcal mol*^−^*^1^), ARG254 (−2.48 kcal mol*^−^*^1^), ARG971 (−2.29 kcal mol*^−^*^1^) and ARG970 (−2.14 kcal mol*^−^*^1^). These results are consistent with the salt bridge analysis presented in section 3, particularly for LYS256 and ARG970, for which favourable salt bridge interactions were identified. In contrast, acidic residues contribute close to zero or unfavourably: for GLU957, the electrostatic term (−56.8 kcal mol*^−^*^1^) is cancelled by the solvation penalty (+58.3 kcal mol*^−^*^1^), yielding a net +0.12 kcal mol*^−^*^1^. Because the contributions of charged residues arise from the difference between two large and opposing terms, and depend strongly on the implicit solvent model and the internal dielectric constant, they should be interpreted with more caution than those of the hydrophobic core.

Overall, the decomposition indicates that MYC-MAX binding is dominated by the hydrophobic core of the leucine zipper, as expected for a coiled-coil dimer. This agreement with the known architecture of bHLHLZ dimers supports the reliability of the ranking.

### 4.3 Triple-method consensus

Residues identified by at least two of the three methods, namely persistent salt bridge participation (Figure 4), MDpocket sub-pocket membership (Table 1), and an MM-GBSA contribution of Δ*G* ≤ −2 kcal mol*^−^*^1^ (Figure 7) were taken as consensus candidate residues (Table 3 and Figure 8). No residue was consistently identified by all three methods, as anticipated, given that each approach interrogates a distinct physical observable. Specifically, geometric cavity occupancy, energetic contribution, and electrostatic persistence constitute fundamentally different criteria and, consequently, are not expected to converge systematically on an identical set of residues.

**Table 3:** Multi-method consensus pipeline of hotspot residues at the MYC-MAX interface.

| **Protein** | **Residue** | **Salt Bridge** | **MM-GBSA ΔG<br>(kcal/mol)** | **MDpocket** | **Score** |
|---|---|---|---|---|---|
| MYC | LEU917 | – | −2.32 ± 0.04 | SP2 | 2/3 |
| MYC | VAL940 | – | −2.16 ± 0.06 | SP3 | 2/3 |
| MYC | ARG970 | ✓ GLU275 (70%) | −2.14 ± 0.35 | – | 2/3 |
| MAX | ILE218 | – | −2.10 ± 0.08 | SP3 | 2/3 |
| MAX | ARG254 | – | −2.48 ± 0.08 | SP6 | 2/3 |
| MAX | LYS256 | ✓ GLU957 (90%) | −3.46 ± 0.11 | – | 2/3 |

**Figure 8:**
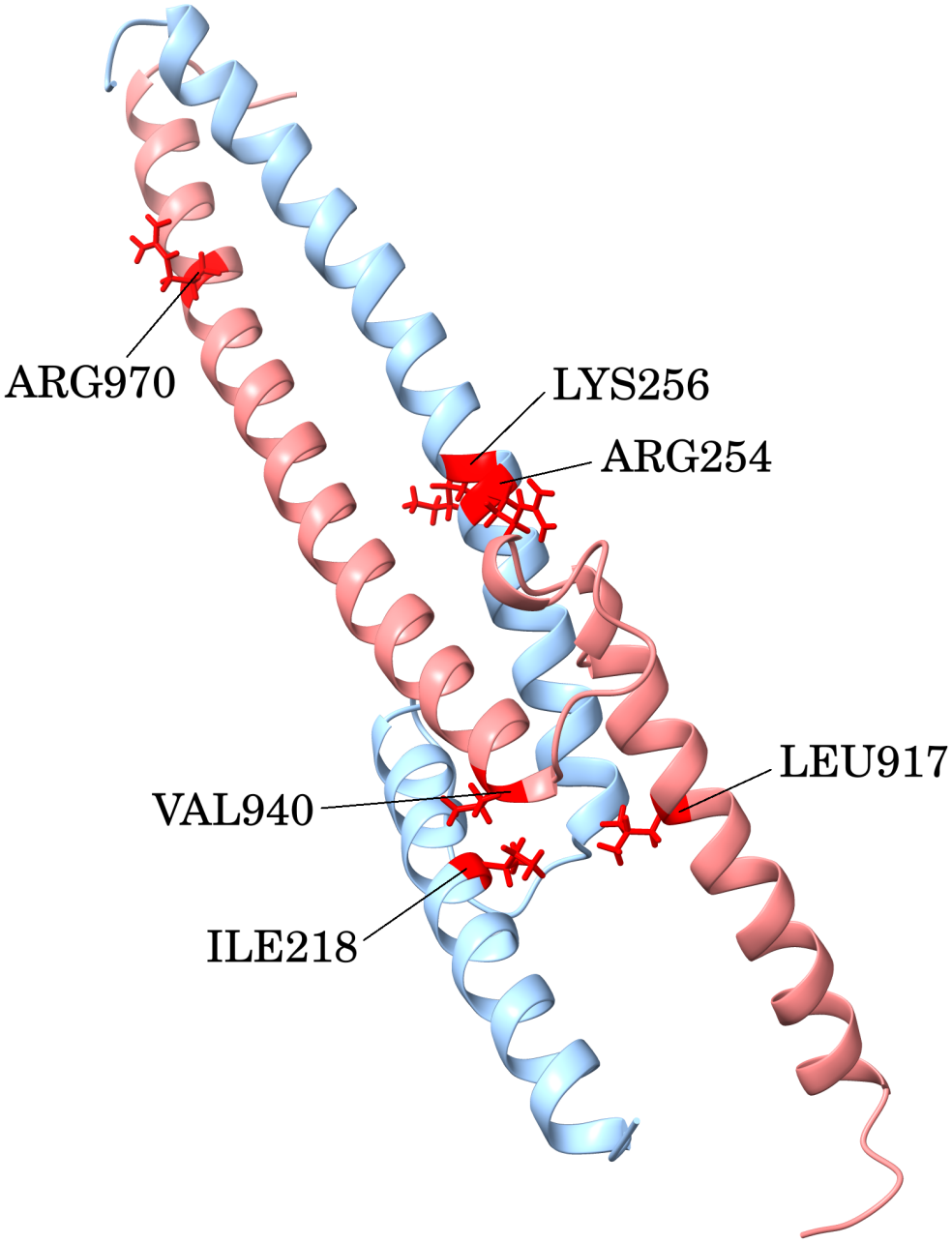
Structural localization of hotspot residues at the MYC-MAX interface. Residues scoring 2/3 across the three methods are shown in red using Licorice representation. MYC and MAX are shown as light red and blue cartoons, respectively.

Six residues scored 2/3 (Table 3). Four of them combine sub-pocket lining with energetic relevance: LEU917 (MYC, SP2), VAL940 (MYC, SP3), ILE218 (MAX, SP3) and ARG254 (MAX, SP6). The remaining two, LYS256 (MAX) and ARG970 (MYC), are the basic partners of the two persistent salt bridges described in section 3. In both bridges, the acidic partner (GLU957, +0.12 kcal mol*^−^*^1^; GLU275, −0.46 kcal mol*^−^*^1^) does not reach the energetic threshold, owing to the desolvation penalty discussed in Section 4.2. Since neither LYS256 nor ARG970 lines a detected cavity, these residues are more suitable as anchor points for peptide-based strategies than as small-molecule binding sites.

Notably, none of the top-ranked hydrophobic core residues of the leucine zipper that dominate the MM-GBSA ranking (Section 4.2) lines any of the six sub-pockets. The energetically most important region of the interface is therefore a tightly packed surface without persistent cavities, a feature typical of protein-protein interfaces that are difficult to target with small molecules.^59^ Candidate binding sites must instead be sought where a moderate energetic contribution coincides with a persistent cavity.

The two interfacial sub-pockets, SP2 and SP3, best fulfill this condition. Each one is lined by hydrophobic residues that contribute favourably to binding, LEU917 and ALA240 in SP2 and VAL940 and ILE218 in SP3, with summed contributions over their lining residues of −3.65 and −4.07 kcal mol*^−^*^1^, respectively (Table S3 of the SI). In contrast, the arginines lining SP2 (ARG913, ARG914 and ARG239) contribute negligibly to net binding energy (+0.09, +0.42 and −0.14 kcal mol*^−^*^1^). Between the two, SP2 is the more persistent and larger cavity (78.9% of frames and 222 Å^3^, compared with 67.0% and 181 Å^3^ for SP3, in Table 2). Moreover, SP2 and SP3 together overlap the basic helix-loop-helix (bHLH) fork site previously predicted by Carabet,^60^ whose two hydrophobic core residues, LEU917 and ILE218, are recovered here as consensus residues. A hydrophobic patch flanked by basic side chains could accommodate ligands combining van der Waals contacts with polar or charged groups, a profile generally considered favourable for PPI inhibitors.^59^ We therefore propose SP2, and secondarily SP3, as candidate cavities for the design of MYC-MAX inhibitors.

The remaining sub-pockets are less supported. SP6 reaches a summed contribution comparable to SP2 and SP3 (−4.11 kcal mol*^−^*^1^, driven by ARG254 and ASN257), but it is formed by MAX alone and is the most polar and least hydrophobic cavity (Table 2). SP1, despite being the most persistent and largest cavity, contains a single lining residue below −1 kcal mol*^−^*^1^ (TYR249, −1.37 kcal mol*^−^*^1^) and is therefore regarded as a persistent surface pocket of MAX rather than an interface candidate. SP4 contains one such residue (TYR949, −1.82 kcal mol*^−^*^1^), and SP5 shows no favourable contribution (+0.65 kcal mol*^−^*^1^).

## Conclusion

c-MYC is a central oncogenic transcription factor whose intrinsic structural disorder has long precluded conventional structure-based drug design. In this work we have performed MD simulations of two systems: isolated c-MYC and the c-MYC:MAX complex in a physiological KCl solution (0.15 M) across three independent replicas of each system, yielding a total simulation time of 3.6 *µ*s. MAX binding markedly stabilized the c-MYC structure, as evidenced by a marked decrease in the average backbone RMSD from 10.55 Å in isolated c-MYC to 2.66 Å in the c-MYC:MAX complex. This stabilization was further supported by reduced per-residue flexibility, as indicated by the RMSF profile, and an increased radius of gyration. The resulting MYC-MAX interface remained stable throughout three independent runs, sustained by a mean of 344 interchain atomic contacts and stabilized by two main salt bridges: LYS256(MAX)-GLU957(MYC) and ARG970(MYC)-GLU275(MAX).

Given the intrinsically disordered and highly dynamic nature of isolated c-MYC in solution observed in this work, disrupting the MYC-MAX protein-protein interaction offers an alternative to targeting the disordered monomer, and a residue-level characterization of the binding interface provides an important foundation for rational inhibitor design. Per-residue MM-GBSA decomposition showed that MYC-MAX binding is dominated by van der Waals packing of the hydrophobic core of the leucine zipper, a tightly packed region that forms no persistent cavity. In parallel, MDpocket identified six sub-pockets at the MYC-MAX interface, two of which (SP2 and SP3) span both protein chains. By integrating cavity detection, energy decomposition and salt bridge persistence, six consensus residues were identified by at least two methods: LEU917, VAL940 and ARG970 in MYC, and ILE218, ARG254 and LYS256 in MAX. The interfacial sub-pockets SP2 and SP3 are the only cavities from both chains lined by energetically relevant residues from the MYC-MAX interface (LEU917 and ALA240 in SP2; VAL940 and ILE218 in SP3), and they overlap a bHLH fork site previously predicted from the static crystal structure. Among them, SP2 was the most persistent and largest interfacial cavity, detected in 78.9% of the pooled simulation frames. The basic partners of the two persistent salt bridges, LYS256 and ARG970, contribute favourably to binding but lie outside any cavity, and may instead inform the design of peptide-based inhibitors, including Omomyc-inspired strategies.

Collectively, our findings provide a structural basis for further investigation of the bHLH interface, and of SP2 in particular, as a target for disrupting MYC-MAX dimerization, guiding both the *in silico* screening of small molecules and the rational design of peptide-based inhibitors targeting key interfacial interactions.

However, some limitations should be acknowledged. Firstly, the simulations were initiated from the DNA-bound crystal structure with the DNA removed, and the influence of DNA on the geometry of the interfacial pockets was not evaluated. Secondly, the MM-GBSA contributions of charged residues depend on the implicit solvent model and the internal dielectric constant, and conformational entropy was not included. Thirdly, the absence of experimental validation and direct inhibitor testing limits conclusions regarding the feasibility of disrupting MYC-MAX dimerization through this region. Future studies combining enhanced conformational sampling, experimental mutagenesis and biochemical evaluation of candidate small molecules or peptides will be necessary to validate the predicted residues and assess the potential of SP2 and SP3 as targets for inhibitor development.

## Data and software availability

The initial structure of the complex of c-MYC:MAX for MD simulations was obtained from the RCSB PDB database (PDB ID: 1NKP). All python scripts used for analyzing the MD simulations of the c-MYC:MAX complex and its individual components, together with the workflow employed in this study, are provided in the repository of Zenodo: https://doi.org/10.5281/zenodo.24377743 and Github: https://github.com/MarcelRochera00/identification-of-candidate-pockets-at-the-myc-max-interface.

## Author Contributions

Marcel Rochera: Writing - original draft, Visualization, Validation, Software, Methodology, Investigation, Formal analysis.

Jordi Marti: Writing - original draft, Writing - review & editing, Resources, Funding acquisition, Conceptualization.

Huixia Lu: Writing - original draft, Writing - review & editing, Validation, Software, Methodology, Conceptualization.

## Declaration of competing interest

The authors declare that they have no known competing financial interests or personal relationships that could have appeared to influence the work reported in this paper.

## Acknowledgement

This work was supported by grants PID-2024-157478NB-C32 and PID2024-157478NB-C33 funded by MCIN/AEI/10.13-039/5011000-11033 and the ”Severo Ochoa” grant CEX2023-001263-S for Centers of Excellence awarded to ICMAB-CSIC. J.M. thanks the *Generalitat de Catalunya* for the support through the grant *Grup de Recerca SGR-Cat2021 Condensed, Complex and Quantum Matter Group* reference 2021SGR-01411 and to the Polytechnic University of Catalonia-Barcelona Tech through the funding AGRUPS. We acknowledge the access to computational resources on the MareNostrum5 supercomputer and the technical support provided by the Barcelona Supercomputing Center (BSC) under projects RES-BCV-2024-2-0006 and RES-BCV-2025-3-0010.

The authors acknowledge the use of Claude Opus 5.5 (Anthropic, https://www.anthropic.com/claude/opus) for technical language polishing, refinement of phrasing to enhance scientific precision, and assistance with Python code development. All AI-assisted code was reviewed, tested, and validated by the authors. The AI tool did not contribute to data generation, scientific interpretation, or the formulation of scientific conclusions. The final manuscript and all reported results were thoroughly reviewed and verified by the authors.

## Supporting Information Available

The Supporting Information contains the time series of the hydrophobicity score, mean local hydrophobic density and polarity score of the six sub-pockets along the pooled trajectory (Figures S1-S3), together with the complete per-residue MM-GBSA energy-term decomposition for the 104 residues analysed (Tables S1 and S2) and the MM-GBSA energetics per sub-pocket (Table S3).

## Notes

https://doi.org/10.5281/zenodo.24377743

### Competing Interest Statement

The authors have declared no competing interest.

