## Supporting Information for "Identification of Candidate Pockets at the MYC-MAX Interface for Protein-Protein Interaction Disruption"

E-mail: jordi.marti@upc.edu; huixia.lu@upc.edu

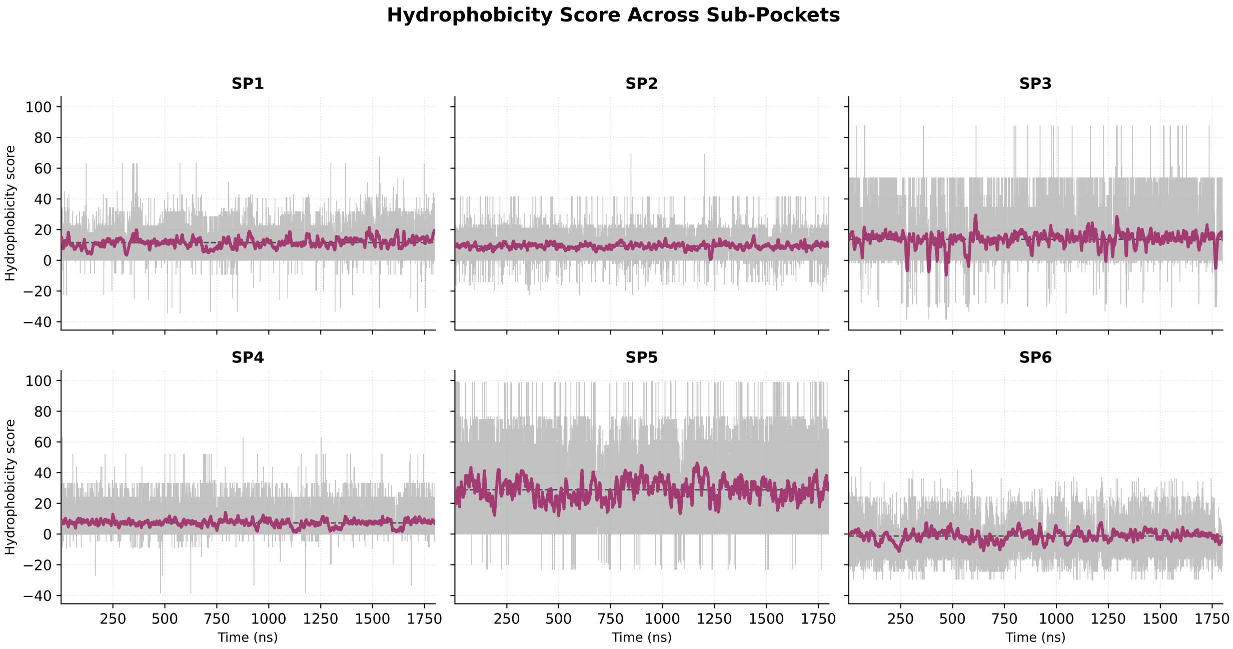


Figure S1: Hydrophobicity score of the six sub-pockets along the pooled 1800 ns trajectory (three 600 ns replicas joined at 600 and 1200 ns). Dashed lines show the average values.

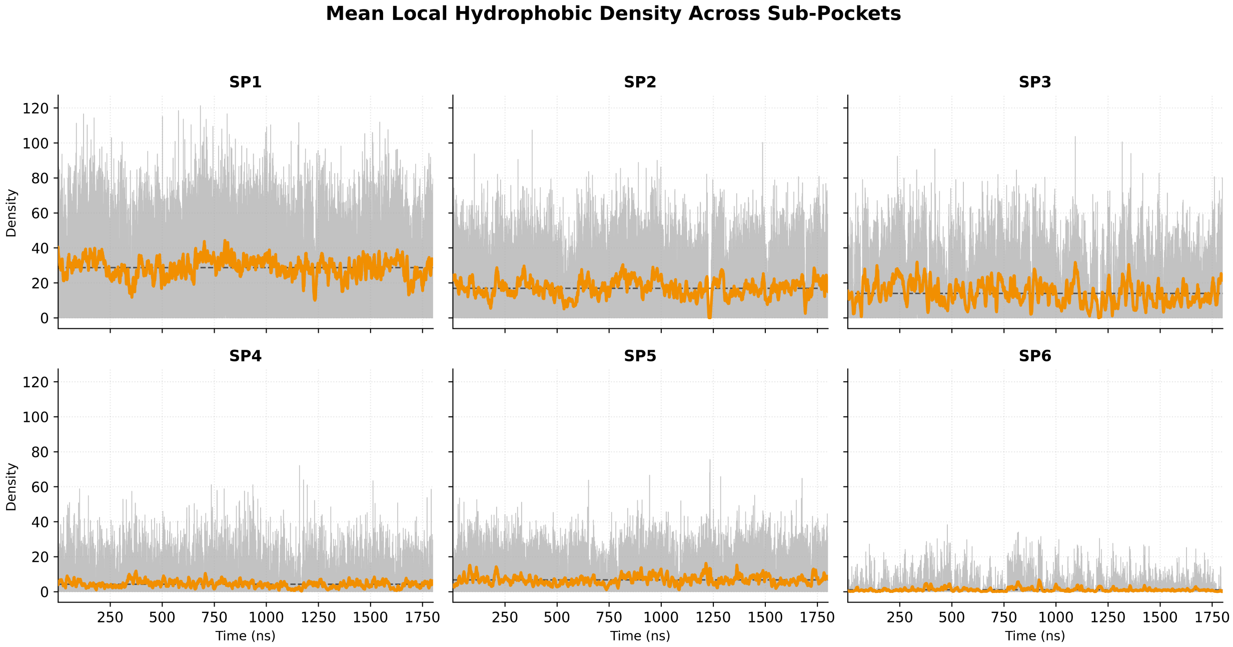


Figure S2: Mean local hydrophobic density of the six sub-pockets along the pooled 1800 ns trajectory. Dashed lines show the average values.

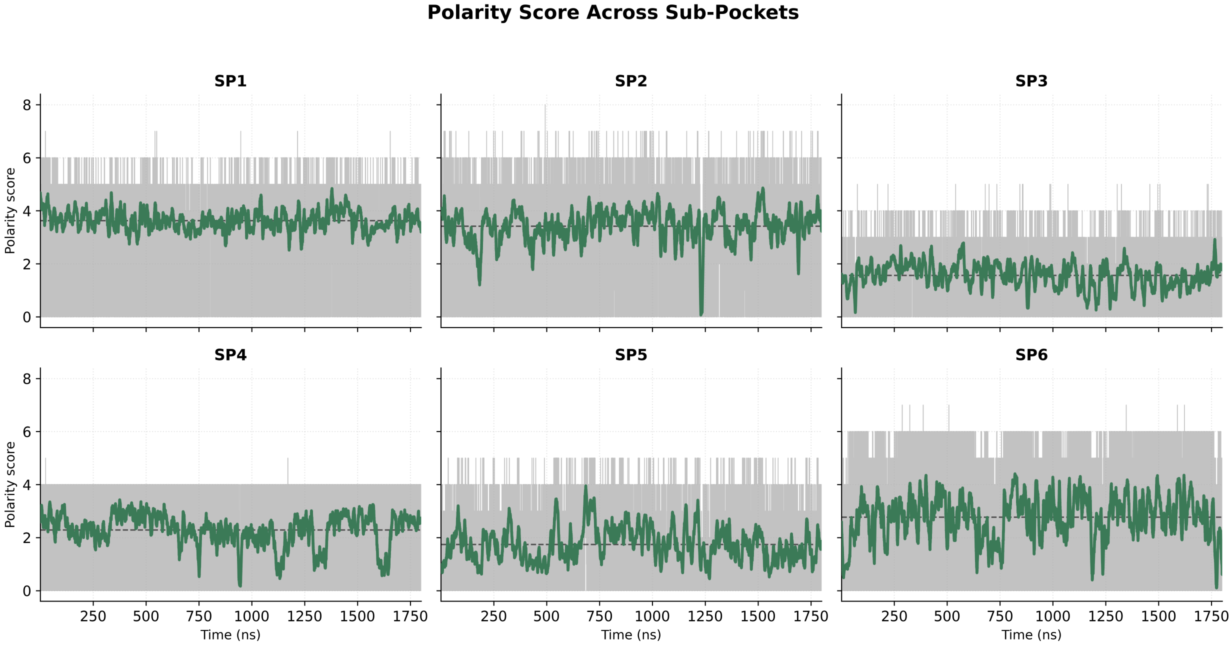


Figure S3: Polarity score of the six sub-pockets along the pooled 1800 ns trajectory. Dashed lines show the average values.

Table S1: Per-residue MM-GBSA energy-term decomposition ($\text{kcal mol}^{-1}$) for the 29 residues with a total $\Delta G \leq -2\,\text{kcal mol}^{-1}$. Values are means over three independent replicas; the standard deviation of the total is computed across replicas. vdW: van der Waals; Elec: gas-phase electrostatic; Polar: polar solvation (generalized Born); Non-polar: non-polar solvation. Rank refers to the position within the full ordering of the 104 residues decomposed in all three replicas; Table S2 lists the remaining 75. Sub-pocket indicates core lining residues (see Table 1 of the main text). Residues marked with † are consensus residues (see Table 3 of the main text).

| Rank | Residue | Protein | Sub-pocket | vdW | Elec | Polar | Non-polar | Total |
|---:|:---|:---|:---|---:|---:|---:|---:|---:|
| 1 | LEU967 | MYC | – | −3.47 | 0.54 | −0.38 | −0.69 | −4.00 ± 0.08 |
| 2 | ILE950 | MYC | – | −3.99 | −0.54 | 1.36 | −0.70 | −3.86 ± 0.02 |
| 3 | ILE250 | MAX | – | −4.01 | 2.60 | −1.74 | −0.70 | −3.85 ± 0.03 |
| 4 | LEU974 | MYC | – | −3.91 | −0.05 | 0.84 | −0.62 | −3.74 ± 0.01 |
| 5 | LEU243 | MAX | – | −4.34 | 2.97 | −1.65 | −0.68 | −3.71 ± 0.01 |
| 6 | LEU267 | MAX | – | −3.53 | −2.90 | 3.39 | −0.64 | −3.68 ± 0.04 |
| 7 | LEU943 | MYC | – | −4.29 | 1.64 | −0.34 | −0.68 | −3.67 ± 0.03 |
| 8 | LEU960 | MYC | – | −3.63 | 1.63 | −0.78 | −0.75 | −3.53 ± 0.07 |
| 9 | LEU274 | MAX | – | −3.53 | 2.14 | −1.43 | −0.65 | −3.48 ± 0.02 |
| 10 | LYS256† | MAX | – | 0.46 | −31.93 | 28.19 | −0.18 | −3.46 ± 0.11 |
| 11 | VAL953 | MYC | – | −2.85 | −0.44 | 0.49 | −0.46 | −3.26 ± 0.07 |
| 12 | MET253 | MAX | – | −3.15 | 1.98 | −1.56 | −0.42 | −3.14 ± 0.01 |
| 13 | VAL278 | MAX | – | −3.22 | 2.23 | −1.58 | −0.51 | −3.08 ± 0.02 |
| 14 | LEU924 | MYC | – | −3.45 | −0.63 | 1.52 | −0.49 | −3.05 ± 0.02 |
| 15 | LEU225 | MAX | – | −3.40 | 2.61 | −1.77 | −0.49 | −3.05 ± 0.04 |
| 16 | LEU981 | MYC | – | −3.05 | −0.21 | 0.95 | −0.62 | −2.93 ± 0.08 |
| 17 | ILE264 | MAX | – | −3.03 | −3.05 | 3.80 | −0.57 | −2.85 ± 0.02 |
| 18 | LEU978 | MYC | – | −2.73 | 0.30 | 0.28 | −0.51 | −2.67 ± 0.02 |
| 19 | GLN927 | MYC | – | −3.06 | −7.78 | 8.91 | −0.64 | −2.57 ± 0.07 |
| 20 | LEU281 | MAX | – | −2.75 | 0.82 | 0.05 | −0.61 | −2.50 ± 0.10 |
| 21 | ARG254† | MAX | SP6 | −2.68 | −13.55 | 14.36 | −0.61 | −2.48 ± 0.08 |
| 22 | LEU917† | MYC | SP2 | −2.52 | 1.88 | −1.19 | −0.48 | −2.32 ± 0.04 |
| 23 | ARG971 | MYC | – | −2.87 | −5.27 | 6.34 | −0.50 | −2.29 ± 0.15 |
| 24 | LYS977 | MYC | – | −1.20 | −22.23 | 21.50 | −0.30 | −2.23 ± 0.19 |
| 25 | VAL940† | MYC | SP3 | −2.28 | 2.19 | −1.63 | −0.45 | −2.16 ± 0.06 |
| 26 | ARG970† | MYC | – | −1.13 | −12.63 | 11.88 | −0.27 | −2.14 ± 0.35 |
| 27 | ILE218† | MAX | SP3 | −2.23 | 1.31 | −0.75 | −0.42 | −2.10 ± 0.08 |
| 28 | GLN954 | MYC | – | −1.91 | −1.51 | 1.67 | −0.34 | −2.09 ± 0.17 |
| 29 | ASN271 | MAX | – | −3.15 | −6.18 | 7.85 | −0.55 | −2.03 ± 0.11 |
| Sum over the 29 residues | | | | −84.9 | −84.1 | 98.6 | −15.5 | −85.9 |

Table S2: Per-residue MM-GBSA energy-term decomposition ($\mathrm{kcal\,mol^{-1}}$) for the remaining 75 of the 104 residues decomposed in all three replicas ($\Delta G > -2\,\mathrm{kcal\,mol^{-1}}$). Together with Table S1 this covers the complete decomposition. Columns, ranking and symbols as in Table S1.

| Rank | Residue | Protein | Sub-pocket | vdW | Elec | Polar | Non-polar | Total |
|---:|:---|:---|:---|---:|---:|---:|---:|---:|
| 30 | ALA240 | MAX | SP2 | −2.12 | 1.45 | −0.88 | −0.41 | −1.96 ± 0.02 |
| 31 | TYR949 | MYC | SP4 | −1.90 | −3.16 | 3.55 | −0.31 | −1.82 ± 0.26 |
| 32 | ASN257 | MAX | SP6 | −3.08 | −1.09 | 2.90 | −0.54 | −1.81 ± 0.05 |
| 33 | LYS268 | MAX | – | −1.07 | −4.51 | 4.32 | −0.25 | −1.51 ± 0.09 |
| 34 | PHE222 | MAX | – | −2.33 | 2.05 | −0.97 | −0.18 | −1.43 ± 0.06 |
| 35 | TYR249 | MAX | SP1 | −1.81 | 1.02 | −0.31 | −0.27 | −1.37 ± 0.08 |
| 36 | PHE921 | MYC | – | −2.24 | 1.29 | −0.17 | −0.14 | −1.25 ± 0.04 |
| 37 | SER920 | MYC | – | −2.05 | 0.55 | 0.73 | −0.38 | −1.16 ± 0.11 |
| 38 | ALA246 | MAX | – | −1.18 | 3.03 | −2.83 | −0.06 | −1.03 ± 0.02 |
| 39 | ALA923 | MYC | – | −0.78 | −1.79 | 1.66 | −0.11 | −1.02 ± 0.01 |
| 40 | THR947 | MYC | – | −2.36 | 0.30 | 1.49 | −0.45 | −1.02 ± 0.04 |
| 41 | ALA946 | MYC | – | −1.14 | 0.53 | −0.34 | −0.05 | −1.00 ± 0.04 |
| 42 | THR247 | MAX | – | −2.69 | 2.60 | −0.34 | −0.46 | −0.89 ± 0.01 |
| 43 | GLN277 | MAX | – | −1.22 | 1.79 | −1.25 | −0.17 | −0.85 ± 0.05 |
| 44 | SER221 | MAX | – | −2.07 | 0.97 | 0.75 | −0.42 | −0.76 ± 0.03 |
| 45 | ARG968 | MYC | – | −1.38 | 3.68 | −2.92 | −0.14 | −0.76 ± 0.01 |
| 46 | HSD260 | MAX | – | −1.89 | −1.13 | 2.70 | −0.31 | −0.63 ± 0.21 |
| 47 | PRO929 | MYC | – | −0.60 | 1.34 | −1.28 | −0.07 | −0.62 ± 0.08 |
| 48 | GLN251 | MAX | – | −1.08 | 1.94 | −1.27 | −0.16 | −0.56 ± 0.05 |
| 49 | GLN261 | MAX | – | −1.17 | −0.17 | 1.00 | −0.17 | −0.52 ± 0.02 |
| 50 | LYS975 | MYC | – | −0.95 | 0.74 | −0.21 | −0.09 | −0.51 ± 0.03 |

*continued on next page*

*Table S2 (continued)*

| Rank | Residue | Protein | Sub-pocket | vdW | Elec | Polar | Non-polar | Total |
|---:|:---|:---|:---|---:|---:|---:|---:|---:|
| 51 | VAL229 | MAX | – | −0.74 | −0.64 | 0.90 | −0.03 | −0.51 ± 0.02 |
| 52 | GLN270 | MAX | – | −0.60 | −1.29 | 1.49 | −0.10 | −0.49 ± 0.11 |
| 53 | GLU275 | MAX | – | −1.07 | −47.14 | 48.04 | −0.29 | −0.46 ± 0.13 |
| 54 | SER224 | MAX | – | −0.80 | 1.89 | −1.41 | −0.12 | −0.44 ± 0.02 |
| 55 | HSD217 | MAX | – | −0.75 | −1.40 | 1.92 | −0.20 | −0.43 ± 0.04 |
| 56 | ILE961 | MYC | – | −0.60 | 1.50 | −1.23 | −0.07 | −0.40 ± 0.03 |
| 57 | ILE928 | MYC | – | −0.72 | 0.15 | 0.23 | −0.02 | −0.36 ± 0.04 |
| 58 | LEU951 | MYC | – | −0.62 | −0.20 | 0.55 | −0.07 | −0.35 ± 0.03 |
| 59 | SER228 | MAX | – | −1.59 | 1.52 | 0.11 | −0.38 | −0.34 ± 0.04 |
| 60 | GLY282 | MAX | – | −0.54 | 0.38 | −0.11 | −0.06 | −0.33 ± 0.04 |
| 61 | ILE242 | MAX | – | −0.39 | 2.26 | −2.19 | 0.00 | −0.32 ± 0.01 |
| 62 | ILE942 | MYC | – | −0.39 | 1.00 | −0.87 | −0.00 | −0.26 ± 0.00 |
| 63 | ARG919 | MYC | – | −0.23 | 29.54 | −29.51 | −0.02 | −0.23 ± 0.25 |
| 64 | PRO230 | MAX | SP1 | −0.38 | −1.58 | 1.77 | −0.03 | −0.22 ± 0.05 |
| 65 | GLY982 | MYC | – | −0.33 | 0.06 | 0.14 | −0.04 | −0.18 ± 0.00 |
| 66 | GLY283 | MAX | – | −0.56 | 0.85 | −0.35 | −0.09 | −0.16 ± 0.07 |
| 67 | ARG239 | MAX | SP2 | −1.31 | 78.12 | −76.78 | −0.17 | −0.14 ± 0.03 |
| 68 | CYS984 | MYC | – | −0.73 | −0.02 | 0.77 | −0.15 | −0.13 ± 0.12 |
| 69 | LEU273 | MAX | – | −0.18 | 0.80 | −0.73 | −0.00 | −0.11 ± 0.00 |
| 70 | GLN241 | MAX | – | −0.40 | 1.08 | −0.75 | −0.03 | −0.11 ± 0.03 |
| 71 | TYR252 | MAX | – | −0.26 | 2.03 | −1.87 | −0.00 | −0.10 ± 0.00 |
| 72 | ALA272 | MAX | – | −0.21 | −0.78 | 0.89 | −0.00 | −0.10 ± 0.01 |
| 73 | LEU966 | MYC | – | −0.19 | 1.29 | −1.19 | −0.00 | −0.09 ± 0.00 |

*continued on next page*

*Table S2 (continued)*

| Rank | Residue | Protein | Sub-pocket | vdW | Elec | Polar | Non-polar | Total |
|---:|:---|:---|:---|---:|---:|---:|---:|---:|
| 74 | LYS944 | MYC | – | −1.02 | 40.55 | −39.39 | −0.23 | −0.09 ± 0.16 |
| 75 | ALA955 | MYC | – | −0.14 | 0.56 | −0.47 | 0.00 | −0.05 ± 0.00 |
| 76 | GLY983 | MYC | – | −0.39 | 0.14 | 0.28 | −0.06 | −0.03 ± 0.05 |
| 77 | GLN276 | MAX | – | −0.16 | 0.25 | −0.10 | 0.00 | −0.01 ± 0.00 |
| 78 | THR259 | MAX | – | −0.13 | −1.22 | 1.34 | −0.00 | −0.01 ± 0.01 |
| 79 | PHE922 | MYC | – | −0.17 | −0.48 | 0.66 | 0.00 | 0.01 ± 0.00 |
| 80 | SER952 | MYC | – | −0.20 | 0.63 | −0.42 | −0.00 | 0.01 ± 0.01 |
| 81 | LYS969 | MYC | – | −0.12 | 10.53 | −10.37 | 0.00 | 0.04 ± 0.00 |
| 82 | GLN958 | MYC | – | −0.19 | 1.16 | −0.89 | 0.00 | 0.07 ± 0.00 |
| 83 | ARG913 | MYC | SP2 | −0.35 | 41.38 | −40.89 | −0.05 | 0.09 ± 0.04 |
| 84 | GLU957 | MYC | – | −0.96 | −56.76 | 58.30 | −0.46 | 0.12 ± 0.05 |
| 85 | LYS959 | MYC | – | −0.23 | 28.06 | −27.68 | −0.00 | 0.14 ± 0.00 |
| 86 | ARG925 | MYC | – | −0.21 | 39.76 | −39.38 | 0.00 | 0.17 ± 0.01 |
| 87 | HSD258 | MAX | SP6 | −0.24 | −0.43 | 0.85 | −0.00 | 0.18 ± 0.01 |
| 88 | ASP926 | MYC | – | −0.24 | −38.83 | 39.27 | −0.01 | 0.19 ± 0.02 |
| 89 | HSD223 | MAX | – | −0.15 | 0.52 | −0.18 | 0.00 | 0.19 ± 0.00 |
| 90 | LYS939 | MYC | SP3 | −0.89 | 60.73 | −59.53 | −0.13 | 0.19 ± 0.07 |
| 91 | ASP965 | MYC | – | −0.14 | −12.49 | 12.86 | 0.00 | 0.23 ± 0.00 |
| 92 | LYS918 | MYC | SP5 | −0.19 | 44.56 | −44.14 | 0.00 | 0.23 ± 0.01 |
| 93 | ARG279 | MAX | – | −0.33 | 29.49 | −28.91 | −0.01 | 0.24 ± 0.01 |
| 94 | GLU248 | MAX | SP1 | −0.23 | −27.60 | 28.09 | 0.00 | 0.25 ± 0.01 |
| 95 | GLU972 | MYC | – | −0.17 | −3.17 | 3.59 | 0.00 | 0.25 ± 0.01 |
| 96 | SER238 | MAX | SP2 | −0.25 | 1.81 | −1.27 | −0.03 | 0.26 ± 0.01 |

*continued on next page*

*Table S2 (continued)*

| Rank | Residue | Protein | Sub-pocket | vdW | Elec | Polar | Non-polar | Total |
|---:|:---|:---|:---|---:|---:|---:|---:|---:|
| 97 | GLU963 | MYC | – | −0.90 | −30.33 | 31.69 | −0.20 | 0.27 ± 0.06 |
| 98 | ARG914 | MYC | SP2, SP5 | −0.18 | 56.29 | −55.68 | −0.01 | 0.42 ± 0.06 |
| 99 | ASP265 | MAX | – | −0.17 | −8.99 | 9.60 | 0.00 | 0.44 ± 0.01 |
| 100 | ASP263 | MAX | – | −0.38 | −9.34 | 10.29 | −0.06 | 0.51 ± 0.02 |
| 101 | GLU916 | MYC | – | −0.74 | −34.36 | 35.74 | −0.13 | 0.52 ± 0.06 |
| 102 | ASP244 | MAX | – | −0.68 | −46.24 | 47.71 | −0.12 | 0.67 ± 0.10 |
| 103 | GLU956 | MYC | – | −1.09 | −39.02 | 40.93 | −0.12 | 0.70 ± 0.04 |
| 104 | GLU964 | MYC | – | −1.86 | −8.16 | 11.62 | −0.33 | 1.27 ± 0.08 |
| Sum over the 75 residues | | | | −61.8 | 119.8 | −70.3 | −9.0 | −21.3 |

Table S3: MM-GBSA energetics per sub-pocket ($\mathrm{kcal\,mol^{-1}}$), obtained by summing the contributions of the core lining residues (Table 1 of the main text) decomposed in all three replicas. Decomposed: number of lining residues present in the decomposition over the total number of lining residues. $n$: number of lining residues with $\Delta G \leq -1\,\mathrm{kcal\,mol^{-1}}$. Lining residues not decomposed in all three replicas: LYS245, ARG214, PRO938, ALA948, LYS945. ARG914, which lines both SP2 and SP5, is counted in both.

| Sub-pocket | Decomposed | $n$ ($\Delta G \leq -1$) | $\Sigma\Delta G$ | $\Sigma$vdW | $\Sigma$(Elec + Polar) |
|:---|:---:|:---:|---:|---:|---:|
| SP1 | 3/4 | 1 | −1.34 | −2.43 | 1.39 |
| SP2 | 6/6 | 2 | −3.65 | −6.73 | 4.23 |
| SP3 | 3/5 | 2 | −4.07 | −5.40 | 2.33 |
| SP4 | 1/3 | 1 | −1.82 | −1.90 | 0.39 |
| SP5 | 2/2 | 0 | 0.65 | −0.37 | 1.03 |
| SP6 | 3/3 | 2 | −4.11 | −5.99 | 3.03 |
